# EasyClone-Dh: Establishing *Debaryomyces hansenii* as a Chassis for Synthetic Biology and Industrial Bioproduction

**DOI:** 10.64898/2026.12.08.772188

**Authors:** Emma Elise Hoch-Schneider, Ulrikke Louise Larsen, Behide Saltepe, Akriti Soni, Michael Krogh. Jensen, Uffe Hasbro Mortensen, Emil Damgaard Jensen, Tomas Strucko

## Abstract

*Debaryomyces hansenii* is a halotolerant, non-pathogenic yeast with broad substrate utilization and the capacity to grow in media containing up to 25% NaCl, making it a promising chassis for sustainable industrial bioproduction. However, the development of *D. hansenii* as a microbial cell factory has been limited by a scarcity of reliable gene-engineering tools. Here, we present EasyClone-Dh, a USER-cloning friendly vector set for CRISPR/Cas9^CUG^ -assisted marker-free integration of heterologous genes into defined genomic loci of *D. hansenii*. We identified and characterised seven integration sites (IS1 - IS7), one on each chromosome, that support stable fluorescent protein production without a measurable fitness cost to the host. We further validated the toolkit by expressing five spectrally distinct fluorescent proteins - mVenus, sYFP2, mKate2, mTurquoise, and yeGFP - and characterised their output by flow cytometry and microscopy. Finally, we have engineered a betaxanthin producing *D. hansenii* and thus demonstrated that EasyClone-Dh supports construction and integration of multi-enzymatic pathways. In conclusion, our plasmid set provides a robust tool for accelerated engineering of *D. hansenii* as a chassis for heterologous pathway expression and sustainable industrial bioproduction.

## Introduction

The halophilic and extremotolerant yeast *Debaryomyces hansenii*, commonly isolated from marine environments and fermented food products such as cheese and sausage, has recently gained attention as a potential chassis for industrial green biotechnology (Navarrete et al. 2022; Huang et al. 2021; Desnos-Ollivier et al. 2008; Ramos-Moreno et al. 2021). This is largely due to its broad substrate utilisation and robust growth under high-salinity conditions (Breuer and Harms 2006; Navarrete et al. 2022). Its osmotolerance allows it to thrive in NaCl concentrations of up to 25% making it uniquely suited to industrial processes that would be inhibitory to the most conventional and non-conventional yeast hosts. (Breuer and Harms 2006; Zaky et al. 2018; Butinar et al. 2005). *D.hansenii* is readily used in the fermented food industry, such as in the making of cheese by adding nutty and malty flavours through the production of aldehydes (Gori et al. 2012; Ramos-Moreno et al. 2021), while it inhibits contaminating molds such as *Cladosporium inversicolor* and *Penicillium roqueforti* (Huang et al. 2021). Thus, *D. hansenii’s* established role in the food system makes it an attractive candidate for biotechnological applications with a growing body of knowledge about its physiology and biotechnological relevance (Breuer and Harms 2006; Navarrete et al. 2022). Despite of *D. hansenii* native salt resistance and natural capability to growth on diverse substrates, including waste-derived carbon sources, its application for heterologous production is still very limited (Breuer and Harms 2006; Estrada et al. 2023; Navarrete et al. 2022; Prista et al. 2016; Li et al. 2026).

In the last decades the relatively low research popularity of this yeast was mainly attributed to “the lack of friendly molecular tools to manipulate this yeast” (Prista et al. 2016). Moreover, *D. hansenii* belongs to the CUG-clade of yeasts, where the codon CUG encodes a serine instead of leucine that is common within Candida species (Nishikawa et al. 1996). In addition, gene targeting is very inefficient in this yeast species due to its innate preference of non-homologous end joining (NHEJ) mechanism to repair DNA double-strand breaks (Spasskaya et al. 2021; Strucko et al. 2021). Thus, genetic engineering tools for expression of heterologous proteins mainly relied on the use of episomal plasmids (Cong et al. 1994; Breuer and Harms 2006; Fukuda et al. 2004). Recently, significant progress has been made in developing precise CRISPR-Cas based genetic engineering tools for *D. hansenii* (Spasskaya et al. 2021; Strucko et al. 2021). We have previously established the CRISPR^CUG^/Cas9 system for *D. hansenii*, that enables precise oligo-mediated genome editing in non-homologous end joining (NHEJ) deficient genetic background. The CRISPR^CUG^/Cas9 method is primarily used for gene inactivation or simple reporter gene integrations by implementing PCR-based linear fragments as repair templates for specifically induced DNA double strand breaks by CRISPR^CUG^/Cas9 (Strucko et al. 2021). However, construction of cell factories often requires transfer of large and complex heterologous metabolic pathways. To achieve this, genetic engineering tools allowing stable genetic integration of multiple heterologous genes are necessary. In baker’s yeast, *S. cerevisiae*, and non-conventional yeast *Yarrowia lipolytica*, genetic integration systems called EasyClone are well established (Dahlin et al. 2021; Jessop-Fabre et al. 2016; Jensen et al. 2014). Thus, introduction of such a toolbox for *D. hansenii* will accelerate its adoption across industrial and biotechnological contexts, broadening its contribution to synthetic biology and planetary health applications.

Here, we establish an EasyClone-Dh toolbox, a USER-cloning friendly vector set for CRISPR/Cas9^CUG^ -assisted marker-free integration of heterologous genes into defined genomic loci of *D. hansenii*. We have characterized seven new integration sites (IS1 - IS7, one on each chromosome) that support marker-free expression of heterologous genes. We demonstrate the applicability of our toolbox by expressing genes of five different fluorescent proteins and two heterologous genes for the yellow pigment (betaxanthin) pathway. This work lays the foundation to establish *D. hansenii* as a viable chassis for expression of multigene heterologous pathways for industrial bioproduction and further efforts into its genome engineering.

## Methods

### Strains and media

*Escherichia coli* DH5α was used for routine plasmid maintenance and cloning, cultivated in Lysogeny Broth (LB) (Bertani 1951) supplemented with 100 mg/L ampicillin. All yeast experiments used the prototrophic, NHEJ-deficient *D. hansenii* strain sDIV165 (ΔKU70; (Strucko et al. 2021)). For cultivation and transformation of *D. hansenii*, yeast extract peptone dextrose (YPD) medium was used, containing 1% yeast extract, 2% peptone, and 2% glucose (and with 2% agar for solid media). Transformants were selected on YPD supplemented with 100 mg/L nourseothricin (NTC; Werner BioAgents).

### DNA assembly methods

All plasmids were constructed using uracil-specific excision reagent (USER) cloning technique (New England Biolabs) following the EasyClone method (Jessop-Fabre et al. 2016; Jensen et al. 2014). Codon optimized synthetic genes were ordered from Twist Bioscience and oligonucleotides from IDT. PCR amplification was performed using 2×Phusion U Master Mix (Thermo Fisher Scientific), and fragments were gel- or column-purified using the NucleoSpin Gel and PCR Clean-up Kit (MACHEREY-NAGEL). Assembled constructs were transformed into chemically competent *E. coli* DH5α by heat shock (at 42°C for 45 sec) and plated on LB agar with ampicillin. Plasmid DNA was extracted using the NucleoSpin Plasmid Miniprep Kit (MACHEREY-NAGEL) and all constructs were verified by Sanger sequencing (Mix2Seq ON, Eurofins) or whole-plasmids sequencing (WPS, Eurofins).

### Selection of loci for integration and construction of gRNA-Cas9 plasmids

Genetic loci for integration were manually selected using the annotated CBS767 genome sequence. One integration site (IS) was selected on each chromosome. The location of each IS was based on the following criteria: i) not closer than 20 kb to centromeres or telomeres, ii) the site should be located between two conversely annotated genes, and iii) all sites are positioned 5’ to 3’ on positive DNA strand. The 20-nt guiding sequences targeting individual integration sites were designed using an CRISPR direct online tool (https://crispr.dbcls.jp/) developed by (Naito et al. 2015). Designed guiding sequences were as follows (excluding PAM sequences): IS1 - GATCGTGGAAGTACCGAATT, IS2 - TCGTCGAGCGATAAGCCTAC, IS3 - CGACATTTCTATATCGTAAT, IS4 - GTTACAGATGATTGCATAGT, IS5 - TGGTATTAGCTGTAAGATTT, IS6 - TCTTATATTACCCAGAACTA and IS7 - ATGGACTAATAAGCTATATA. The assembly of specific gRNA-Cas9 plasmids targeting integration loci was done by USER-cloning as previously described in (Strucko et al. 2021). For each new gRNA-Cas9 vector two PCR fragments, constituting necessary gRNA expression cassette elements, were PCR amplified from pDIV515 plasmid template and USER-cloned into linearized (*AsiSI/Nb.Bsm*I) pDIV489 backbone (See Supplementary Figure S1). The resulting gRNA-Cas9 expressing plasmids were denoted as pDIV674-IS1, pDIV675-IS2, pDIV676-IS3, pDIV677-IS4, pDIV744-IS5, pDIV745-IS6, and pDIV729-IS7. The double gRNA expressing plasmid (pDIV771) simultaneously targeting IS1 and IS2 sites was assembled by USER-cloning three PCR fragments constituting all necessary gRNA expression cassette elements into linearized (*AsiSI/Nb.Bsm*I) pDIV489 backbone as described before (Strucko et al. 2021). All primers used for gRNA-Cas9 plasmid assembly are listed in Supplementary TableS1.

### Construction of integrative plasmids

The set of site-specific integrative plasmids containing 500bp homology arms were constructed as follows. Each plasmid was assembled by inserting three PCR fragments into a linearized (*PacI/Nt.BbvCI*) pAC125 backbone (Hansen et al. 2011). The generic cloning strategy is depicted in Supplementary Figure S2 and primer sequences used for PCRs are shown in Supplementary TableS1. The resulting EasyClone-type integrative vectors were denoted as pDIV951 - pDIV957 that target IS1 - IS7 loci, respectively, and are listed in Supplementary TableS1.

Vectors harboring genes coding fluorescent proteins were assembled using standard EasyClone vector assembly methods described elsewhere (Jensen et al. 2014). In brief; in all cases the promoter regions were amplified from genomic DNA of *D.hansenii* CBS767 with primers pairs equipped with standard uracil tails. Open reading frames (ORF) coding for codon optimized *sYFP2*, *mKate2*, *mTurquoise* and *yeGFP* were PCR-amplified from synthetic geneblocks with primers pairs containing standard uracil tails. Eventually, unique promoter-*ORFs* combinations were USER-cloned into (*AsiSI/Nb.Bsm*I) linearized pDIV951 (IS1) backbone. Resulting plasmids were denoted as pEHS182 (*sYFP2*), pEHS183 (*mKate2*), pEHS184 (*mTurquoise*), and pEHS185 (*yeGFP*). Similarly, plasmids harboring genes constituting betaxanthin biosynthetic pathway (gene variants from (Babaei et al. 2023)) were assembled using standard EasyClone assembly (see above). In brief; the *Dh_TDH3* promoter region was PCR-amplified from genomic DNA of *D. hansenii* CBS767. The codon optimized 4,5-dopa-estradiol-dioxygenase (*BgDOD1)* and tyrosine hydroxylase (*CYP76AD1)* were PCR-amplified from synthetic GeneBlocks. Lastly, PCR fragments containing promoter *Dh_TDH3* and ORF of *BgDOD1* were USER-cloned into pDIV951 (IS1) backbone, and fragments containing promoter *Dh_TDH3* and ORF of *CYP76AD1* - into linearized pDIV952 (IS2) backbone. All primers and plasmids used for assembly of integrative vectors are listed in Supplementary TableS1.

### Preparation of linear repair templates for integration

Fluorescent protein (*Aa_TEF1p_mVenus*) expressing DNA fragments targeting individual integrations sites were prepared by PCR amplification using pDIV213 (Strucko et al. 2021) plasmid as a template using primer pairs equipped with IS-specific tails (See Supplementary Figure S3).

Linear gene-targeting substrates expressing other heterologous genes of interest were amplified by PCR using readily cloned integrative plasmids (see above) with IS specific primer pairs (See Supplementary Table S1). In short; IS1 targeting substrate expressing sYFP2 was amplified from pEHS182, mKate2 from pEHS183, mTurquoise from pEHS184, and yeGFP from pEHS185 plasmids. Linear repair templates for expression of betaxanthin pathway genes were amplified from two different plasmids: IS1 targeting substrate coding for CYP76AD1 enzyme was PCR-amplified from pEHS197, and IS2 site specific fragment containing expression cassette for BgDOD1 enzyme was amplified from pEHS210 plasmid.

### Preparation of D. hansenii electrocompetent cells

This protocol is adapted from Strucko et al. 2023 with slight modifications for *D. hansenii* (Strucko et al. 2023). Strain sDIV165 (*D. hansenii* strain CBS 767 with *ΔKU70* from (Strucko et al. 2021)1 was grown overnight at 25°C in 5 mL of YPD medium at 200 rpm within a sterile 50 mL Falcon tube with filter top (Greiner Bio-One, CELLSTAR® CELLREACTOR TUBE, 50 ML). Following overnight growth, 500 µL of the culture was re-inoculated into 50 mL of fresh YPD medium in a sterile, non-bevelled shake flask. The cultures were incubated at 25°C with shaking for 10-12 hours until the optical density at 600 nm (OD600) reached approximately 1.5. A treatment buffer was prepared by combining the following components: 3 mL of 1 M Lithium acetate, 10 mL of 1 M Sorbitol, 0.5 mL of 1 M Tris-HCl (pH 8.5), and 0.5 mL of 1 M Dithiothreitol (DTT). Sterile MilliQ water was added to bring the total volume to 50 mL. This solution was kept on ice until use. Cells were harvested by transferring the culture to a sterile 50 mL falcon tube, followed by centrifugation at 3000 g for 5 minutes. The supernatant was discarded, and the cell pellet was resuspended in 25 mL of sterile water. The cells were centrifuged again at 3000 g for 5 minutes, and the supernatant was removed. Each cell pellet was resuspended in 15 mL of freshly prepared treatment buffer. The suspension was incubated at room temperature for 30 minutes. Following incubation, the cells were centrifuged at 3000 g for 5 minutes, and the supernatant was discarded. All subsequent steps were performed on ice. The cell pellet was resuspended in 1 mL of ice-cold 1 M Sorbitol and transferred to a sterile 2 mL Eppendorf tube. The cells were centrifuged at 8000 g for 1 minute, and the supernatant was removed by pipetting. The pellet was then resuspended in 1 mL of fresh, ice-cold 1 M Sorbitol. This washing step was repeated twice more. For an initial OD600 of 1.5, the final cell suspension was sufficient for ten transformations. The cells were resuspended in a volume of ice-cold 1 M Sorbitol corresponding to 200 µL per transformation. Cells were then stored at -80°C until transformation in 1.5 ml Eppendorf tubes.

### D. hansenii genetic transformation by electroporation

This protocol is adapted from (Strucko et al. 2023) with slight modifications for *D. hansenii –* such as recovery temperature, growth time and amount of cells plated. Frozen competent yeast cells were placed on ice and thawed for 20-30 minutes before use. Electroporation cuvettes (0.2 cm-gap Gene Pulser/MicroPulser) were chilled on ice for at least 5 minutes before use. For each transformation, 1 μg of plasmid or linear DNA fragment was added to the competent cells. This mixture was incubated on ice for 5 minutes. The cells and DNA were then transferred into the pre-chilled electroporation cuvettes. Electroporation was conducted using a Bio-Rad MicroPulser machine with *voltage: 2300, capacitance: 50, resistance: 100*. Immediately after electroporation, the cuvettes were placed back on ice, and 1 mL of ice-cold YPD/1 M Sorbitol media was added to each cuvette. The mixture was incubated on ice for at least 5 minutes. The cell suspension was then transferred into sterile 2 mL Eppendorf vials. Following electroporation, the Eppendorf tubes containing the transformed cells were placed on a rack and incubated at 25°C for 3 hours without shaking to allow for recovery. The cells were then centrifuged at 8000 g for 1 minute, and the supernatant was removed. The cell pellet was resuspended in 200 µL of YPD/1 M Sorbitol. An aliquot of 100 µL of the transformed cell suspension was plated onto YPD plates supplemented with 100 mg/L nourseothricin. The selective plates were incubated at room temperature for 3-4 days or until visible colonies appeared.

### Yeast strain construction procedure

All yeast genetic transformations were performed using electroporation method (see text above). In all cases positive (pDIV489 plasmid) and negative (No DNA) controls were used in transformation experiments.

Strains used for characterization of new integrations sites were constructed by cotransformation of site-specific gRNA-cas9 plasmid and linear PCR-derived repair templates expressing mVenus flanked with short corresponding site-specific (65 bp) homology regions, see Table 1. Resulting colonies were photographed using the Reshape Discovery and quantified using the Reshape colony counting tool.

**Table 1.** DNA combinations for site-specific integrations of mVenus expressing cassettes. All PCR fragments were derived from pDIV213.

| **gRNA-Cas9 plasmid** | **PCR Repair template** |
|---|---|
| pDIV674 | IS1-Aa_Tef1-mVenus |
| pDIV675 | IS2-Aa_Tef1-mVenus |
| pDIV676 | IS3-Aa_Tef1-mVenus |
| pDIV677 | IS4-Aa_Tef1-mVenus |
| pDIV744 | IS5-Aa_Tef1-mVenus |
| pDIV745 | IS6-Aa_Tef1-mVenus |
| pDIV729 | IS7-Aa_Tef1-mVenus |

Yeast strains expressing different fluorescent proteins were constructed by cotransforming IS1 site-specific gRNA-cas9 plasmid (pDIV674) and linear PCR-derived repair templates different fluorescent proteins flanked with short IS1 site-specific (65 bp) homology regions, see Table 2.

**Table 2.** DNA combinations to integrate various fluorescence proteins in the IS1 locus. In all cases repair templates were cotransformed with gRNA-cas9 plasmid (pDIV674).

| **Fluorescent protein** | **PCR Repair template** |
|---|---|
| sYFP2 | pEHS182 derived |
| mKate2 | pEHS183 derived |
| mTurquoise | pEHS184 derived |
| yeGFP | pEHS185 derived |

The betaxanthin-producing strain was constructed by integrating *BgDOD1_Sc* and *CYP76AD1*, both under the control of the *Dh_TDH3* promoter, into IS1 and IS2 respectively. This was done by cotransformation of double gRNA expressing plasmid (pDIV771) and two linear fragments derived from plasmids pEHS197 (for CYP76AD1) and pEHS210 (for BgDOD1_Sc).

### Strain validation using colony PCR

Yeast transformants were validated by colony PCR (cPCR) to confirm insertion of genes of interest into the intended genetic locus. Fluorescent colonies were screened by colony PCR using a primer pair consisting of a 5’ primer binding upstream of the insertion site and an internal primer annealing within the integrated expression cassette (Supplementary Table S1). PCR was performed using Red Taq DNA Polymerase 2× Master Mix (VWR) using the manufacturer’s recommended conditions and PCR products were resolved on 1% TAE-agarose gels.

### Loci stability and strain growth with mVenus integration

To assess mVenus expression stability at each integration site, fluorescence was monitored over 48 hours. Strains were pre-cultured overnight in YPD at 25°C, 200 rpm, then diluted to OD600 = 0.2 in fresh YPD and transferred in triplicate to a 96-well black flat-bottom microplate (200 µL per well). Fluorescence (ex. 485 nm / em. 528 nm) and absorbance (600 nm) were measured every 30 minutes over 48 hours on a Synergy Mx plate reader (BioTek) at 30°C with continuous orbital shaking between reads. The non-fluorescent parental strain sDIV165 was included on each plate as a background control.

### Flow cytometry analysis

For flow cytometry, cells were grown from single colonies overnight in 500 µL synthetic complete medium at 25°C, 200 rpm, then incubated for 6 hours in a 96-well plate at 25°C, 300 rpm in three technical replicates prior to analysis. Flow cytometry was performed on an Agilent NovoCyte Quanteon (flow rate: 24 µL/min, core diameter: 10 µm, mixing speed: 1000 rpm), recording 10,000 events per well. Cells were gated for singlets and median fluorescence intensity per replicate was plotted for the relevant detection channel. Data was analyzed in FlowJo^TM^ and visualized in GraphPad Prism Software.

### Live-cell fluorescence confocal microscopy

Live-cell imaging was performed on Debaryomyces hansenii cells expressing fluorescent proteins. Cells were grown for 16–18 h in YPD at 30 °C with shaking at 200 rpm. Cultures were then diluted 1:1 (v/v) in sterile Milli-Q water, and 15–20 µL of cell suspension was applied to clean glass slides (76 × 26 mm; Hounisen, DK) and covered with a 15 × 15 mm coverslip (Menzel-Gläser, DE).

Fluorescence images were acquired using the Leica STELLARIS8 confocal laser scanning microscope with a DM6 stand and a tunable white light laser (WLL) and a 63×/1.4 NA oil immersion objective. The pinhole was set to 1 Airy unit while the laser intensity was maintained at 70% throughout acquisition. Excitation wavelengths and emission detection ranges for each fluorophore are listed in Table 3. Images were acquired with a line average of 4 and processed in ImageJ (Schindelin et al. 2012). Only linear adjustments to brightness and contrast were applied for display, using identical settings for all images of the same fluorophore.

**Table 3.** Excitation wavelengths and emission detection ranges for each fluorophore.

| **Fluorophore** | **Excitation wavelength** | **Emission Spectra** |
|---|---|---|
| GFP | 488 nm | 500 – 600 nm |
| mVenus | 510 nm | 520 – 600 nm |
| mKate2 | 588 nm | 600 – 700 nm |
| mTurquoise | 440 nm | 465 – 520 nm |

## Results and discussion

To enable efficient and streamlined genome engineering in *D. hansenii*, we developed the EasyClone-Dh toolset (see Figure 1) that utilizes CRISPR-Cas9^CUG^-mediated induction of locus-specific double-strand breaks (DSBs) followed by homology-directed repair (HDR) that enables precise, marker-free integration of gene/s of interest (*GOIs*). The gene expression cassettes (GECs) containing one or more *GOIs* can be first assembled into integrative vectors equipped with locus-specific homology regions. Integration of *GOIs* is achieved by co-transformation of linearized locus specific plasmid with corresponding gRNA-Cas9 expressing vector. Furthermore, multiplex genome engineering can be accomplished by the simultaneous delivery of multiple donor constructs and corresponding gRNA-Cas9 plasmids, enabling integration of several GECs in a single transformation experiment. Thus, this strategy overcomes a major limitation of conventional genetic engineering approaches that usually depend on repetitive transformation events and marker recycling procedures.

**Figure 1.**
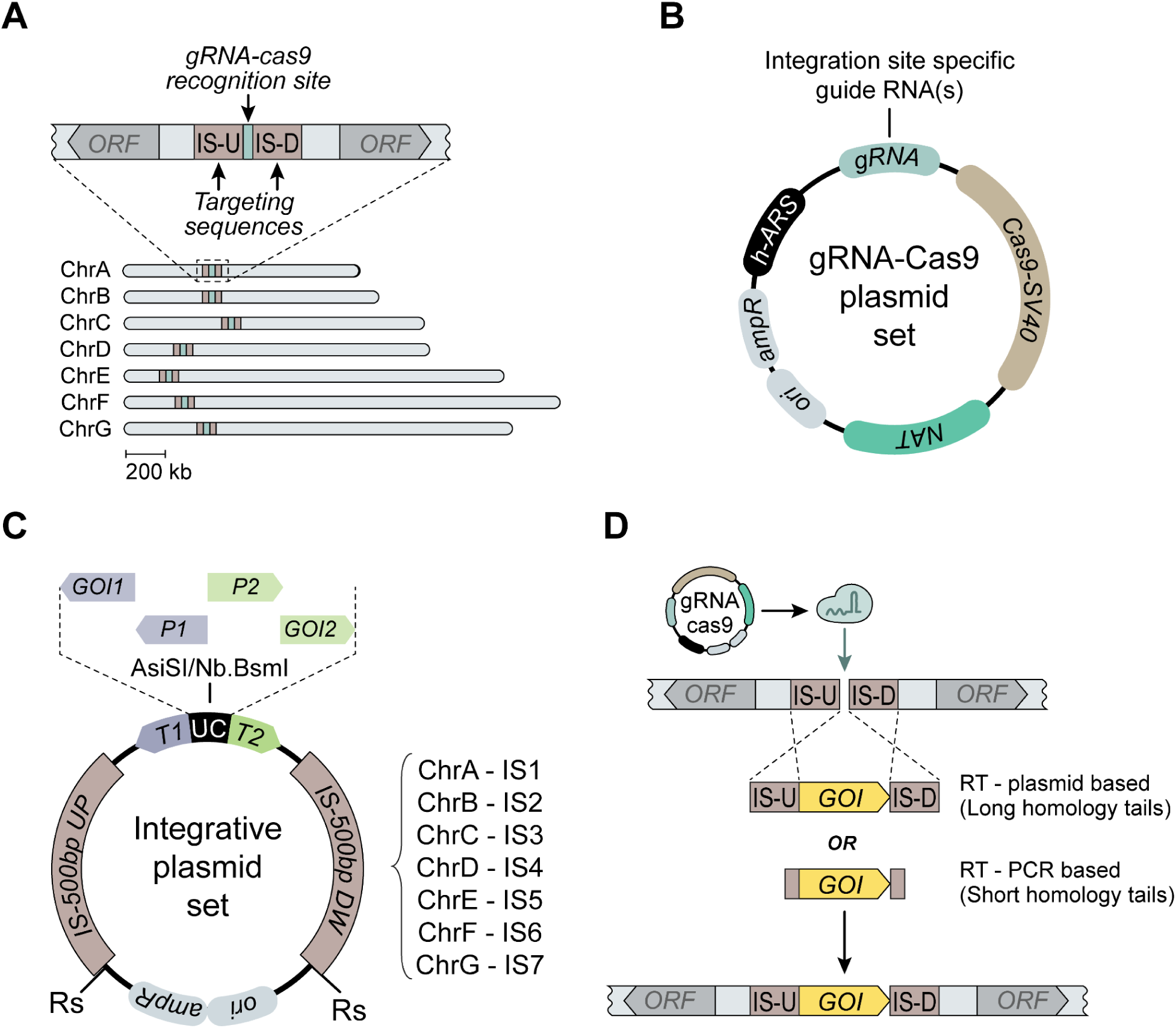
Schematic representation of the EasyClone-Dh toolset. (A) Integration site (IS) distribution across all (ChrA to ChrG) chromosomes on *D. hansenii*. Each “IS” was selected in the intergenic locus of two conversely positioned ORFs. (B) Schematic map of a gRNA-cas9 expressing shuttle vector designed to target a specific locus of the *D. hansenii* genome. Plasmids for different integration sites differ at the gRNA expression cassette that was cloned into the pDIV489 backbone, see Materials and Methods. (C) Schematic map representing a set of integrative plasmids with 500bp-long specific targeting sequences for each IS. Vectors are equipped with bidirectional terminators T1 - Sc.Adh1t and T2 - Sc.Cyc1t that are interspaced with UC - USER cloning site. The setup is readily equipped for cloning of two (*GOI1* and *GOI2* driven by two promoters of interest - P1 and P2. Vectors also contain Rs - restriction sites (*Not*I and *Swa*I) for linearization prior integration into the genome. (D) An example of a single integration event of *GOI* into a chosen IS. RT - repair template can be a PCR fragment equipped with short (65 bp) homology regions or linear fragment with long (500 bp) homology regions originating from the integrative plasmids (C).

### *Construction of an EasyClone*-*Dh integration platform for D. hansenii*

The EasyClone-Dh genetic toolkit relies on integration of *GOI*s into specific chromosomal loci of *D. hansenii*. Thus, we first set out to define seven integration sites (IS1-IS7) one on each of the *D. hansenii* chromosomes (ChrA-ChrG) respectively. Putative genomic sites were manually selected based on the annotated *D. hansenii* CBS767 sequence. Each IS was positioned at a minimum of 20 kb distance from telomeric sequences and within an intergenic region of two divergently oriented genes (see Figure 1A and Materials and Methods).

For each putative IS we have located 20-nt Cas9 guiding sequences and constructed individual gRNA-Cas9 expressing plasmids (Figure 1B). The basic genetic architecture of these plasmids was adopted from our previous study (Strucko et al. 2021). All gRNA-Cas9 plasmids contain an *E. coli* vector backbone and necessary yeast specific elements: 1) a locus specific gRNA expression cassette, 2) a CUG codon-free and codon-optimized *Cas9^CUG^* gene from *Streptococcus pyogenes*, 3) a CUG codon-free and codon-optimized NAT selection marker and, 4) an autonomously replicating sequence (h-ARS) for vector maintenance.

Next, we produced corresponding integrative vectors that contain homology arms matching the specific upstream (IS-U) and downstream (IS-D) target sites (Figure 1C). The plasmid design was adopted from the EasyClone-MarkerFree toolset (Jessop-Fabre et al. 2016) in Materials and Methods. Each vector contains upstream (UP) and downstream (DW) *D.hansenii* genomic sequences of approximately 500 bp designed to target an IS - specific locus, and divergently positioned terminator sequences of *S. cerevisiae ADH1* (*T1*) and *CYC1* (*T2*), see Figure 1C. One or more genes of interest (*GOI1* and *GOI2*) can be assembled into integrative vectors using a single of bidirectional promoters of choice (*P1*, *P2*) by USER-fusion or other well-established cloning methods (see Materials and Methods). Prior transformation of yeast, the integrative vectors should be linearized by restriction enzymes - *Not*I or *Swa*I (Rs) to liberate a site-specific linear GEC that serves as a donor to repair the Cas9-mediated cleavage by homologous recombination machinery. Alternatively, GECs can be constructed by simple PCR reaction using primers with tails containing short (at least 65 bp) IS-specific sequences (Figure 1D).

Lastly, the plasmid set described above is designed to match genetic sequences of the commonly used *D. hansenii* CBC767 strain background. In addition, to support efficient and streamlined gene targeting NHEJ-deficient mutant (i.e., previously constructed sDIV165 strain (Strucko et al. 2021)) should be used as a host for genetic engineering purposes.

### Validation of candidate integration sites for EasyClone-Dh toolbox

Multiple studies in both conventional and non-conventional yeasts have demonstrated that genomic position can influence expression levels of integrated heterologous genes most likely due chromatin organization, transcriptional activity, and other factors (Flagfeldt et al. 2009; Mikkelsen et al. 2012; Dahlin et al. 2021; Li et al. 2026). Thus, an ideal (a.k.a. neutral) IS should support consistent and predictable expression levels of integrated *GOI* across different transformants without significantly affecting the host fitness. Furthermore, mutants with integrated *GOIs* should maintain stable expression levels in prolonged cultivation experiments.

To facilitate characterization of the putative integration sites we have constructed PCR-based GEC coding for expression of yellow fluorescent protein mVenus driven by the heterologous (derived from *Arxula adeninivorans*) *Aa_TEF1* promoter (see Table 1 and Supplementary Figure S3). Each linear GEC had an IS-specific up- and downstream short targeting sequence. We then individually co-transformed GECs with the corresponding gRNA-Cas9 plasmids into previously developed sDIV165 strain background that carries a *ku70* deletion (Strucko et al. 2021). In all cases we obtained transformants that were able to form comparable numbers of colonies on selective media supplemented with nourseothricin (Figure 2A and Supplementary Figure S4 and S5). Notably, transformation plates with intended integration of mVenus into IS3, formed colonies of heterogeneous sizes and morphology, unlike in the rest of the cases (Supplementary Figure S4). Upon inspection of the transformation plates under fluorescence light, yellow colonies were observed for all seven mutants (IS1 - IS7) carrying the GEC integrated at their respective IS. We observed that in six mutants (IS1, IS2, IS4, IS5, IS6 and IS7) fluorescent colonies represented more that 85% of the total colonies formed.

**Figure 2.**
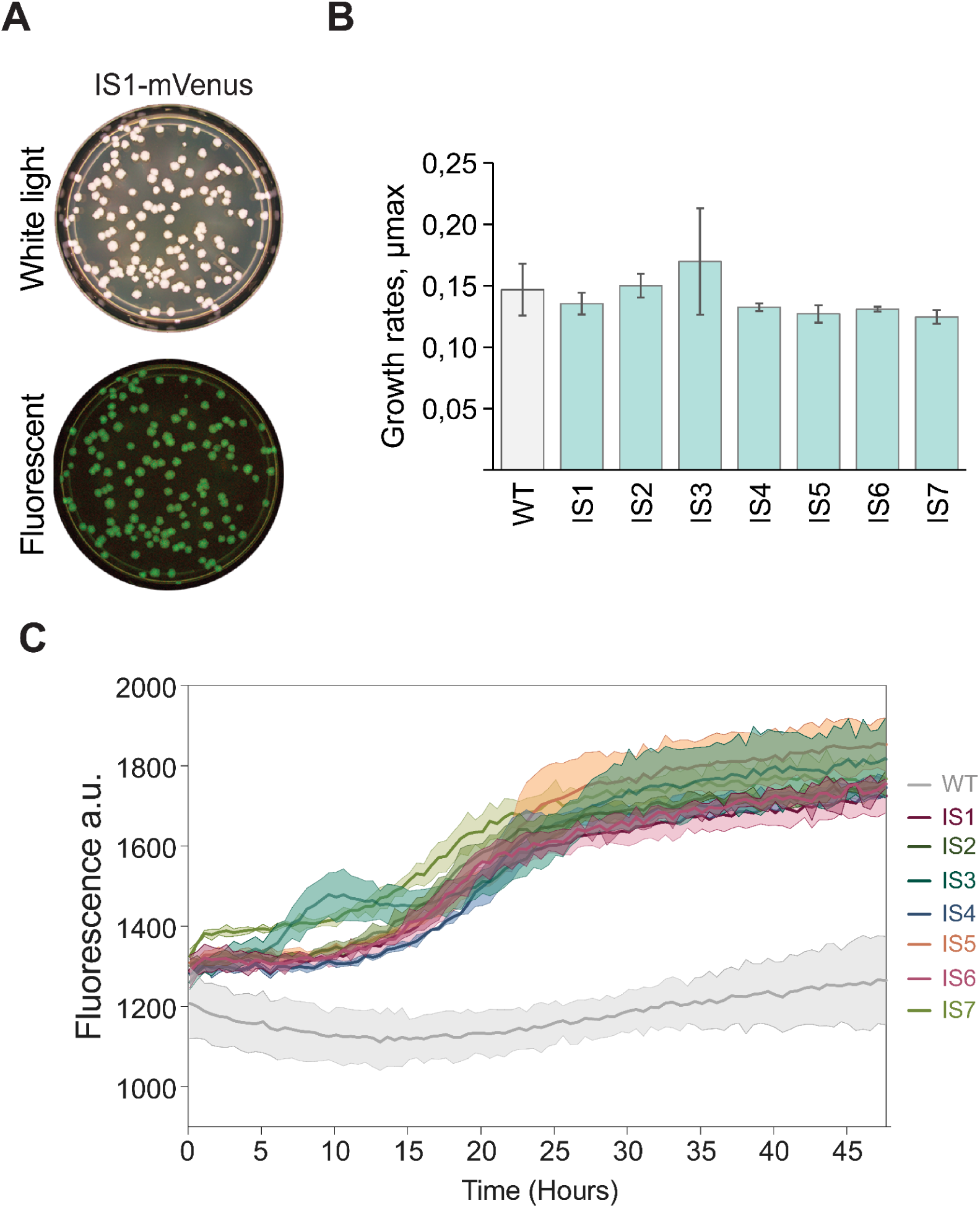
Characterization of putative integration sites in *D. hansenii*. (A) Representative transformation plates showing total colonies (white light) and fluorescent colonies (fluorescent) for *Aa_TEF1p-*mVenus integration at IS1. Transformants were selected on YPD+NTC plates. Photos were taken using the Reshape Discovery and quantified using the Reshape colony counting tool. (B) Estimated maximum growth rates. Grey bar - WT control, green bars - mutants with integrated mVenus GEC at individual ISs. Error bars represent standard deviation based on three biological replicates (n=3). (C) Characterization of genomic integration sites (IS1-IS7) for mVenus expression. Fluorescence was monitored over 48 hours using a GFP channel (excitation 485 nm, emission 535 nm). The WT strain, sDIV165 (*KU70Δ*) was used as a negative control. Lines represent the mean of three technical replicates (n=3) with shaded areas indicating ± standard deviation.

However, plates with IS3 mutants exhibited less than 10% of fluorescent colonies (Supplementary Figure S5). The latter results suggest that integration into IS3 results in a high number of false-positive colonies.

We next cultivated mutant and non-modified parent strains sDIV165 in liquid media for 48 hours and monitored to record growth curves (Supplementary Figure S6) and development of yellow fluorescent signal (Supplementary Figure S7). Maximum growth (µmax) rates varied from 0.125 h⁻¹ (IS7) to 0.170 h⁻¹ (IS3), compared with 0.147 ± 0.021 h⁻¹ for the WT control (Figure 2B). However, the differences in µmax were not significant among strains (one-way ANOVA, p = 0.10), and none of the mutants differed significantly from the WT control (Dunnett’s test, all adjusted p ≥ 0.49). These results strongly indicate that integration of heterologous genes into any of the newly defined IS does not affect the fitness of the host cells under the given cultivation conditions. However, we note that physiological characterization was done only in one type of media (rich YPD) and one mode of cultivation - small scale batch fermentation in microtiter plate format. Thus, diverse growth media and cultivation modes need to be further investigated for better evaluation of physiological effects of gene integration at the newly defined ISs.

Strains carrying mVenus GEC integrated at all seven loci (IS1 - IS7) showed a clear increase in fluorescence relative to the WT (sDIV165) control, which remained flat throughout the growth period. Yellow fluorescence signal in the mutant strains began to rise between approximately 10 and 15 hours, consistent with exponential growth-phase expression, before plateauing at around 25-30 hours at values approaching 1750-2000 a.u. (Figure 2C). The fluorescence profiles closely followed the biomass formation and reached comparable maximum fluorescence levels, suggesting that mVenus expression is not strongly influenced by chromosomal context at any of the tested IS. Interestingly, in the case of IS3 integrants, both biomass formation and fluorescent signal displayed dual-phase growth profiles. This observation strongly suggests that heterologous gene integration at IS3 might have interference with the host’s metabolic and/or gene regulatory networks. Taken together with the growth and fluorescence data, it is safe to assume that the six ISs (IS1, 2, 4, 5, 6, and 7) can be considered reliable integration sites, while IS3, despite its efficient expression levels in the given conditions, should be used with caution.

### EasyClone-Dh toolbox supports efficient expression of one or more GECs

We next set out to investigate if the EasyClone-Dh toolset can support other GECs. Thus, we constructed five new GECs expressing fluorescent proteins - mVenus, sYFP, mKate2, mTurquoise, and yeGFP. In all cases, the GECs contained *D. hansenii* native promoter *TDH3* driving the expression of fluorescent proteins, and short homology sequences targeting IS1. Obtained mutants were assessed by fluorescence microscopy and flow cytometry. All fluorescent proteins were expressed homogeneously in cytoplasm. Microscopy confirmed that mutants produced clear, distinct fluorescence signals in the expected spectral ranges, with bright punctate or whole-cell fluorescence visible against a dark background in the fluorescent channel and confirmed by overlay with the brightfield image (Figure 3A). In addition, flow cytometry was used to quantitatively characterize each fluorescent protein across four detection channels, enabling assessment of signal intensity and spectral separation between proteins (See Supplementary Figure S8). These results indicate that IS1 is a reliable integration site and can support expression of a number of different heterologous genes.

**Figure 3.**
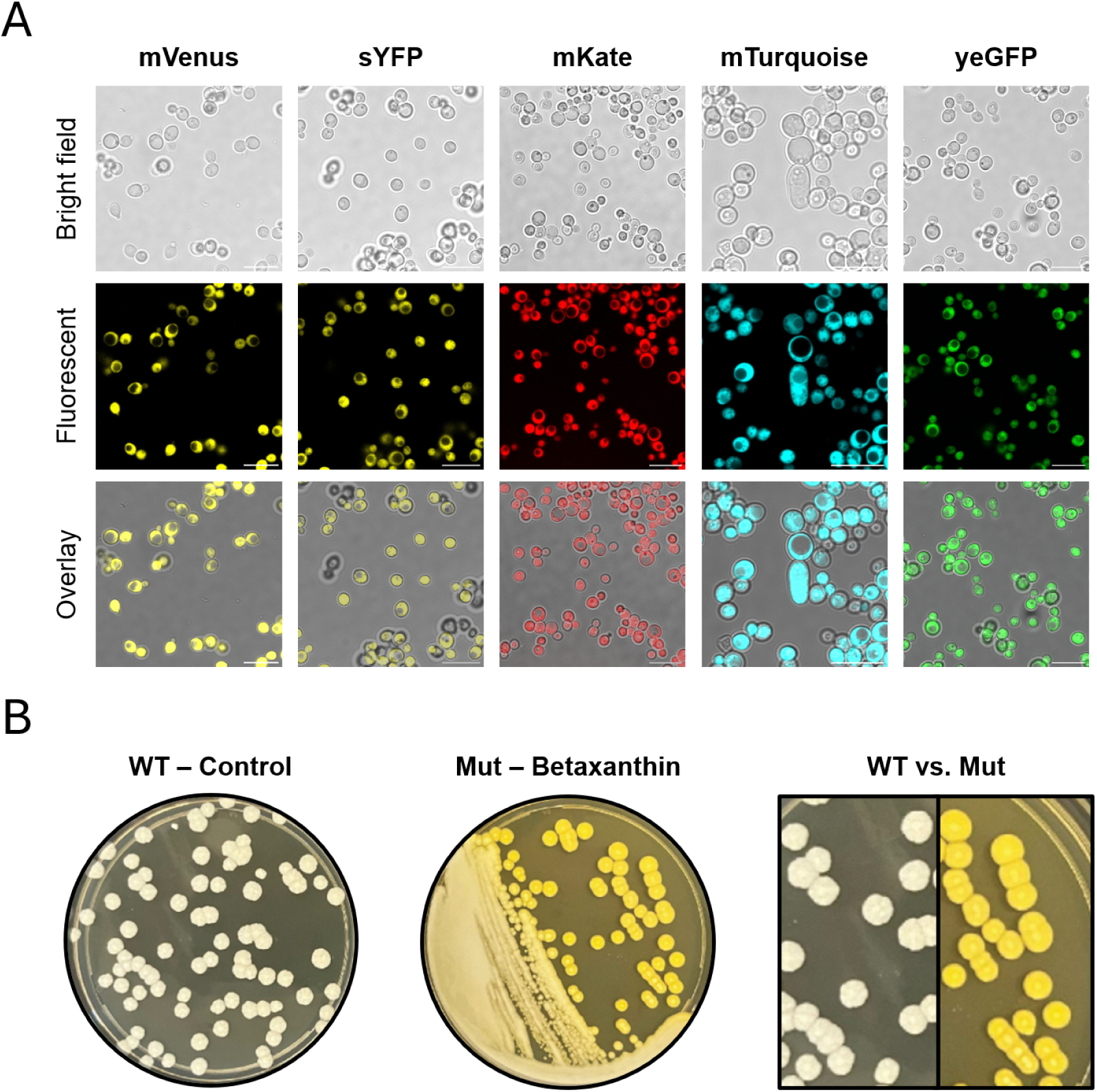
Characterization of fluorescent proteins expressed in *D. hansenii*. (A) Fluorescence microscopy images of *D. hansenii* strains expressing mVenus, sYFP, mKate2, mTurquoise, and yeGFP. For each strain, fluorescent, brightfield, and overlay images are shown. Scale bars = 10 µm. (B) Colony pigmentation of *D. hansenii* strains on solid medium. The left image shows the non-fluorescent parent (WT) strain (white colonies); the middle image shows a Mutant strain (Mut) co-expressing *BgDOD1* and *CYP76AD1* under the *Dh_TDH3* promoter, resulting in visually distinct yellow colonies consistent with betaxanthin accumulation, and the right image is a side-by-side comparison of the WT vs Mut.

Lastly, we have implemented the EasyClone-Dh utility for pathway engineering, a proof-of-concept betaxanthin biosynthesis pathway assembly in *D. hansenii.* We have achieved this by co-transforming two individual integrative plasmid-derived GEC harboring BgDOD1_Sc targeting into IS1 and CYP76AD1 targeting into IS2, together with a dual-gRNA expressing plasmid (pDIV771). Both genes were placed under the control of the Dh_TDH3 promoter. Colonies carrying the pathway construct displayed a distinct yellow pigmentation (Figure 3B), in contrast to the white colonies of the non-producing control strain. This result confirms that the characterised toolset supports multiplex integration of two GECs at two distinct ISs, allowing construction of two-gene biosynthetic pathway in one transformation event, and that the resulting metabolic output is readily detectable without specialised equipment. Moreover, to the best of our knowledge, this is the first example of the betaxanthin being heterologously expressed in *D. hansenii*, however, the production yields were not analytically quantified in this study.

## Concluding remarks

In this study, we presented EasyClone-Dh, a tailormade toolbox for targeted and efficient genome engineering in *Debaryomyces hansenii* CBS767. We established and validated a set of seven novel chromosomal ISs that support precise integration of heterologous DNA without measurable fitness cost to the host. Furthermore, we developed a complementary vector set for assembly and integration of *GOIs* with corresponding site-specific gRNA-Cas9 expressing plasmids, enabling efficient and streamlined strain engineering workflows. Our results show that newly characterized ISs support successful integration and stable expression of yellow fluorescent reporter, and four other spectrally distinct fluorescent proteins. More importantly, we demonstrate successful assembly of heterologous betaxanthin (aromatic amino acid derived yellow pigment) metabolic pathway in *D. hansenii*.

In conclusion, we have expanded the repertoire of characterized genomic loci and provided a ready-to-use vector collection, EasyClone-Dh, that significantly simplifies genetic manipulation of *D. hansenii*. We envision that this platform together with recently extended knowledge of functional promoters (Li et al. 2026) will accelerate both fundamental studies and industrial biotechnology applications of this emerging non-conventional yeast and serve as a foundation for future development of advanced synthetic biology tools in *D. hansenii*.

## Acknowledgements

Authors would like to thank Peter Christopher Greisen and Adrian Enrique Gadar Lopez for assistance in initial preparation of cloning vectors for this study. This work was funded by Innovation Fund Denmark, Grant no. 6150-00031B.9, The Novo Nordisk Foundation grant numbers NNF20CC0035580 (center grant) and NNF25SA0109652, and HORIZON-CL6-2023-CircBio-01-11 grant number 101135438 to MKJ.

## Data availability

Supplementary Information includes all characterized genetic part sequences, lists of primers, plasmids, integration components, and growth curves.

## Author contributions

E.E.H.S.: Investigation, Formal analysis, Data curation, Writing - original draft. U.L.L.: Investigation, Formal analysis, Data curation.

B.S.: Investigation, Formal analysis, Data curation. A.S.: Investigation, Formal analysis, Data curation.

M.K.J.: Supervision, Writing, Funding acquisition,- review & editing.

U.M.: Supervision, Project administration, Writing, Funding acquisition,- review & editing.

E.D.J.: Supervision, Project administration, Funding acquisition, Writing - review & editing.

T.S.: Conceptualization, Methodology, Formal analysis, Supervision, Project administration, Writing - review & editing.

