## Supplementary material for "EasyClone-Dh: Establishing *Debaryomyces hansenii* as a Chassis for Synthetic Biology and Industrial Bioproduction": Supplementary File1-EasyClone-Dh.pdf

Emil D. Jensen: emdaje@dtu.dk and Tomas Strucko: tomst@dtu.dk


### List of Supplementary Figures:


**S1**. General strategy for gRNA-Cas9 plasmid assembly for D*. hansenii.*

**S2**. General strategy for assembly of EasyClone-Dh integrative vectors.

**S3**. General strategy for generating linear PCR-based repair templates (RT) with short homology sequences.

**S4**. Transformation plate images.

**S5**. Transformation efficiency plot.

**S6**. Growth curves on the strains with integrated mVenus expression cassettes at the individual ISs.

**S7**. Fluorescence characterization.

**S8**. Flow cytometry analysis of fluorescence intensity (a.u.).


### List of Supplementary Tables:

Sequences Primers, plasmids (attached as Supplementary File S2)

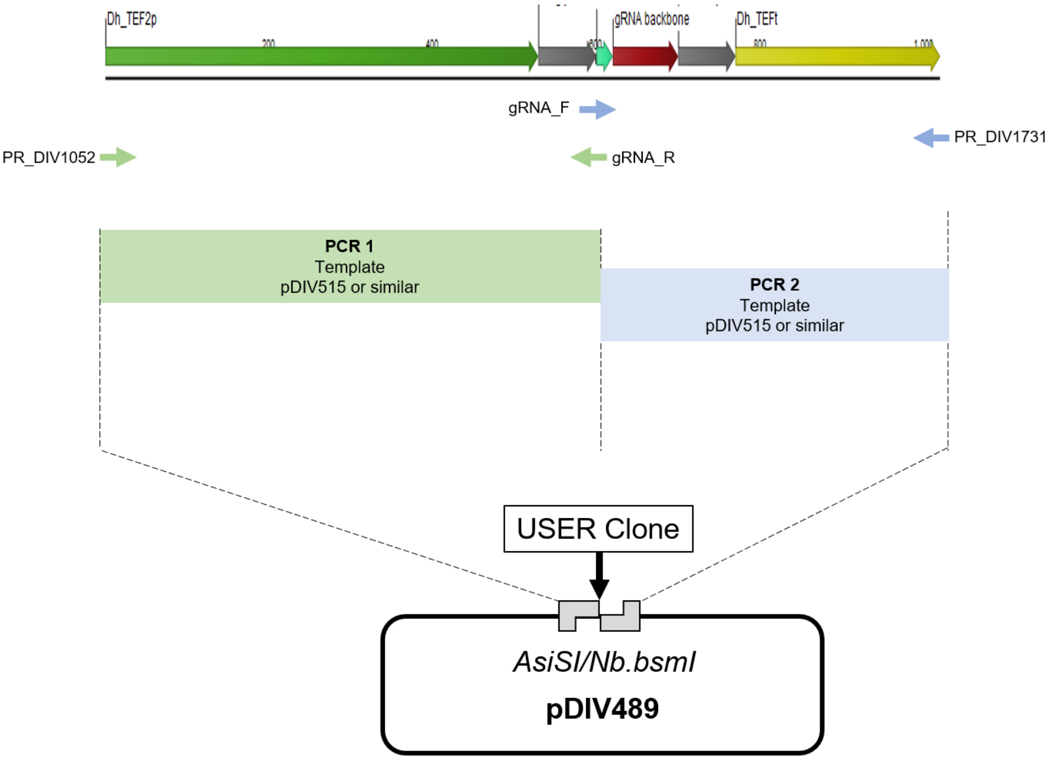


**Supplementary Figure S1. General strategy for gRNA-Cas9 plasmid assembly for *D. hansenii*.** Colored arrows show primer binding direction. Colored rectangles represent resulting PCR fragments. Text inside the colored bar denotes DNA templates used for PCR. See Supplementary Table S1 for specific primer sequences.

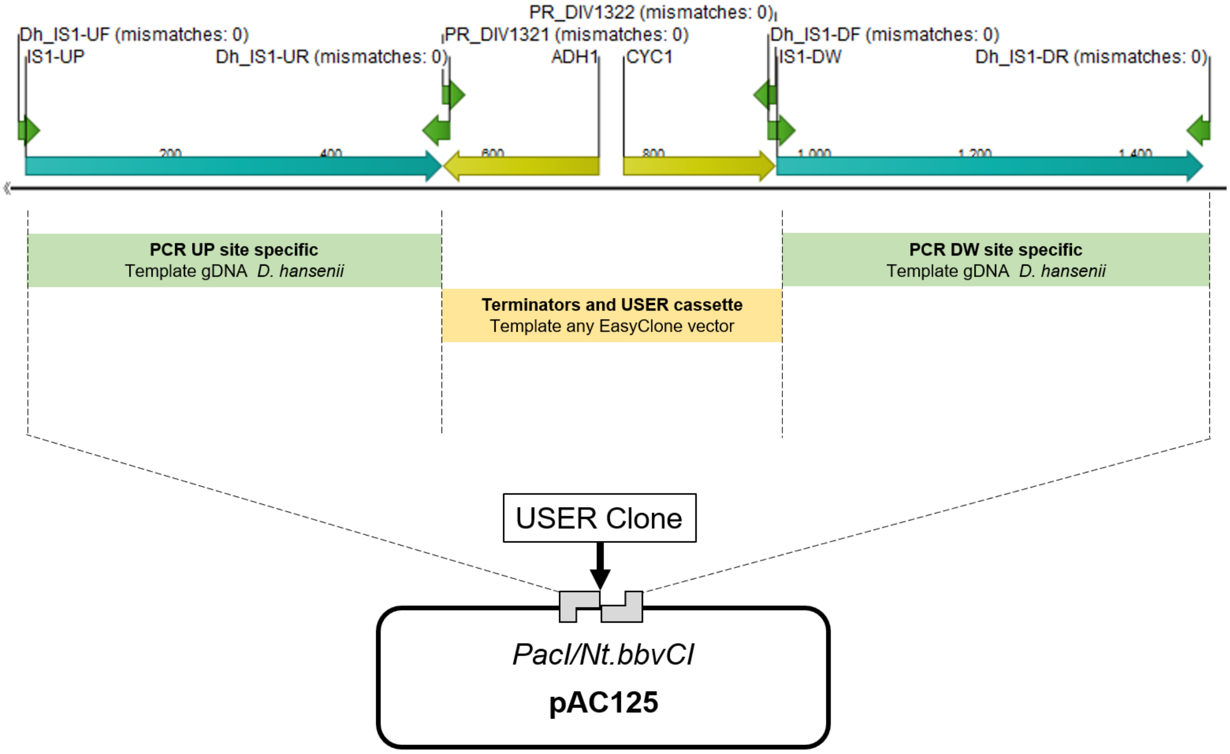

**Supplementary Figure S2. General strategy for assembly of EasyClone Dh integrative vectors.** Colored arrows show primer binding direction. Colored rectangles represent resulting PCR fragments. Text inside the colored bar denotes DNA templates used for PCR. See Supplementary Table S1 for specific primer sequences.

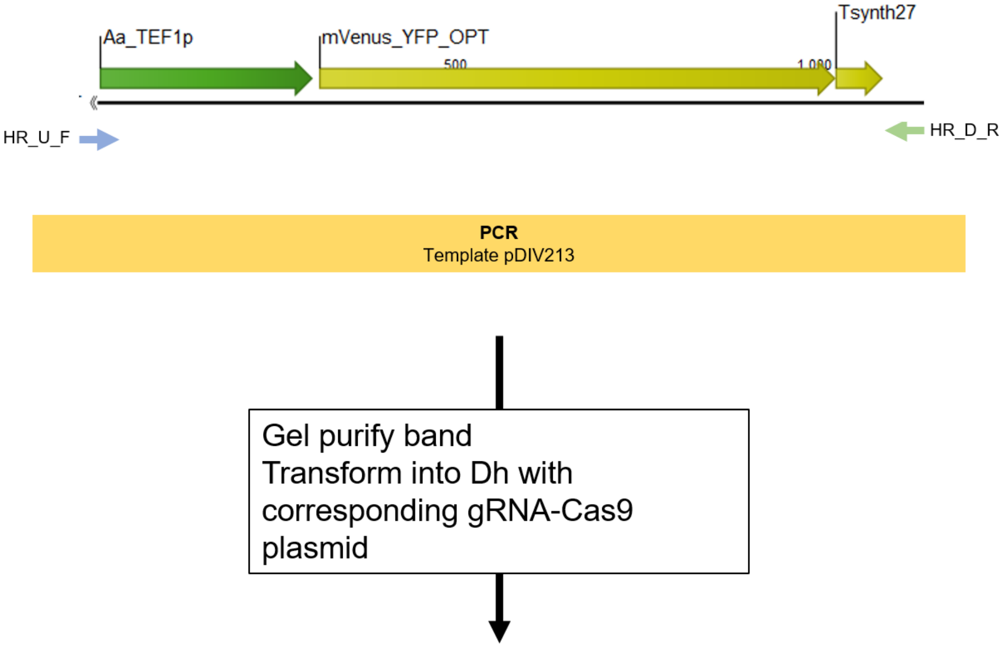


**Supplementary Figure S3. General strategy for generating linear PCR-based repair templates (RT) with short homology sequences.** Colored arrows show primer binding direction. Colored rectangles represent resulting PCR fragments. Text inside the colored bar denotes DNA templates used for PCR. See Supplementary Table S1 for specific primer sequences.

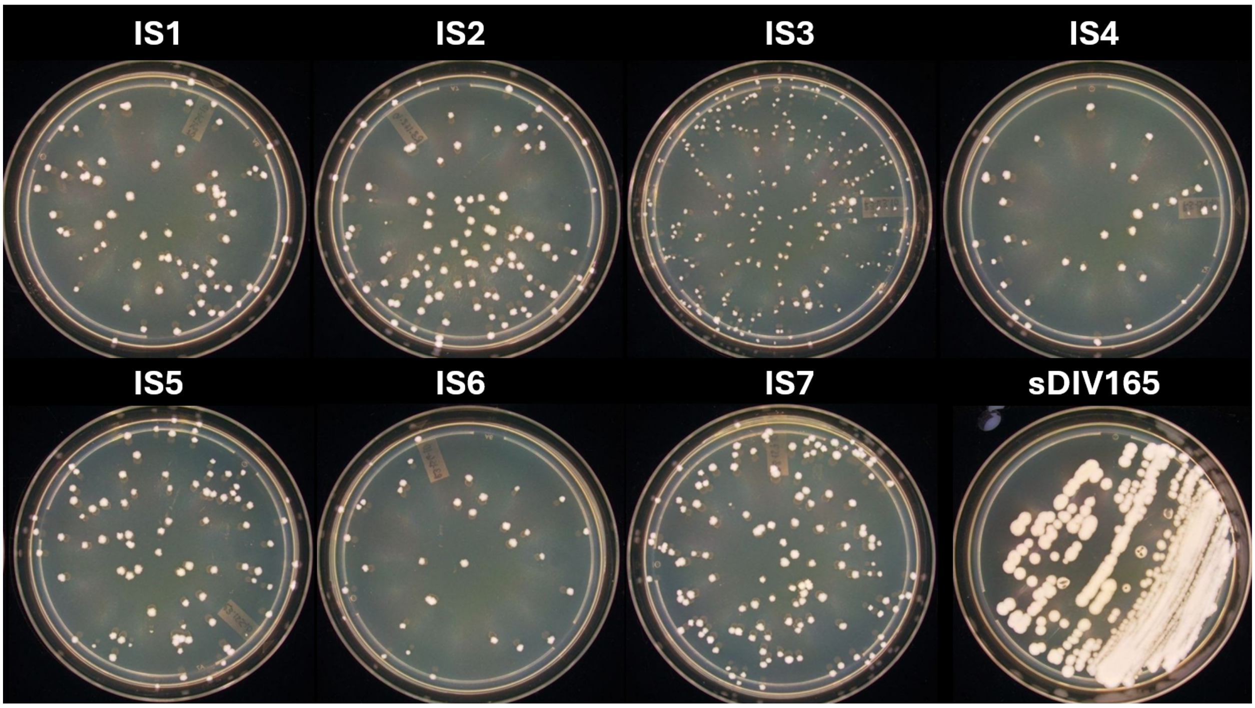


**Supplementary Figure S4. Transformation plate images.** One representative of each transformation plate with mVenus integrated into specific locus (IS1 to IS7)

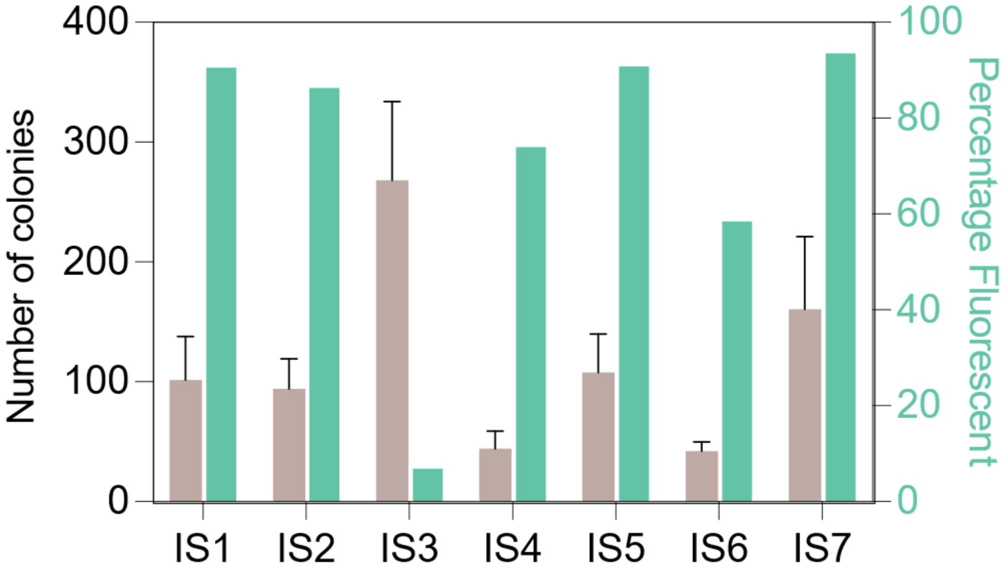


**Supplementary Figure S5. Transformation efficiency plot.** Quantification of total colonies (grey bars, left axis) and percentage of fluorescent colonies indicating successful integration (green bars, right axis) for all seven loci. IS3 produced the highest number of total colonies but exhibited the lowest integration efficiency (~7%), with most colonies representing non-fluorescent escapes. In contrast, IS1, IS2, IS5, and IS7 demonstrated high integration efficiency (>80%), while IS4 and IS6 showed intermediate performance. Error bars on black bars represent standard deviation from biological replicates (n=3).

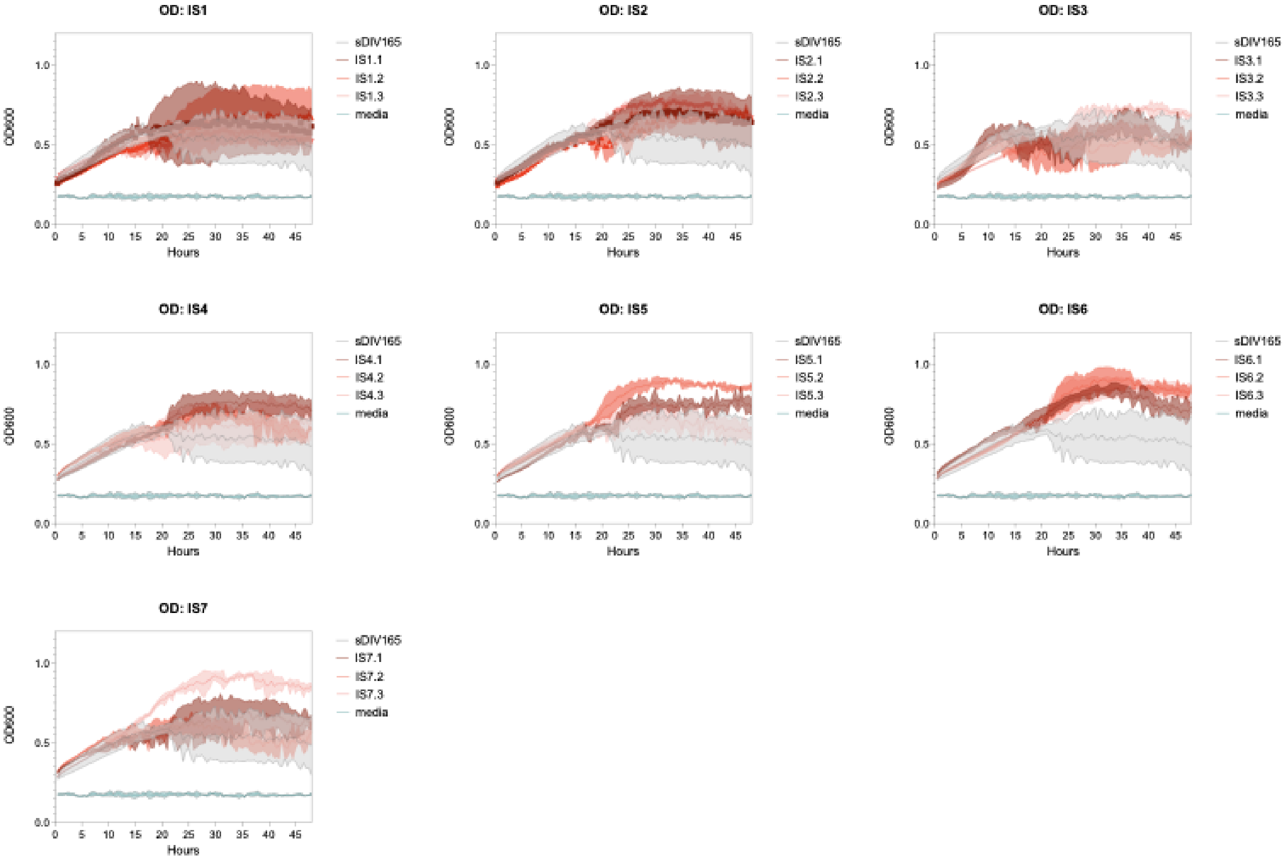


**Supplementary Figure S6. Growth curves.** All strains were cultured in YPD medium without selection at 28°C in 200 µL volumes, starting at OD600 0.2. Each validated transformant was cultured using three biological replicates (curves shaded in red) along with unmodified strain sDIV165 (grey shaded curves) and blank control - media withoutcells (green shade curves).

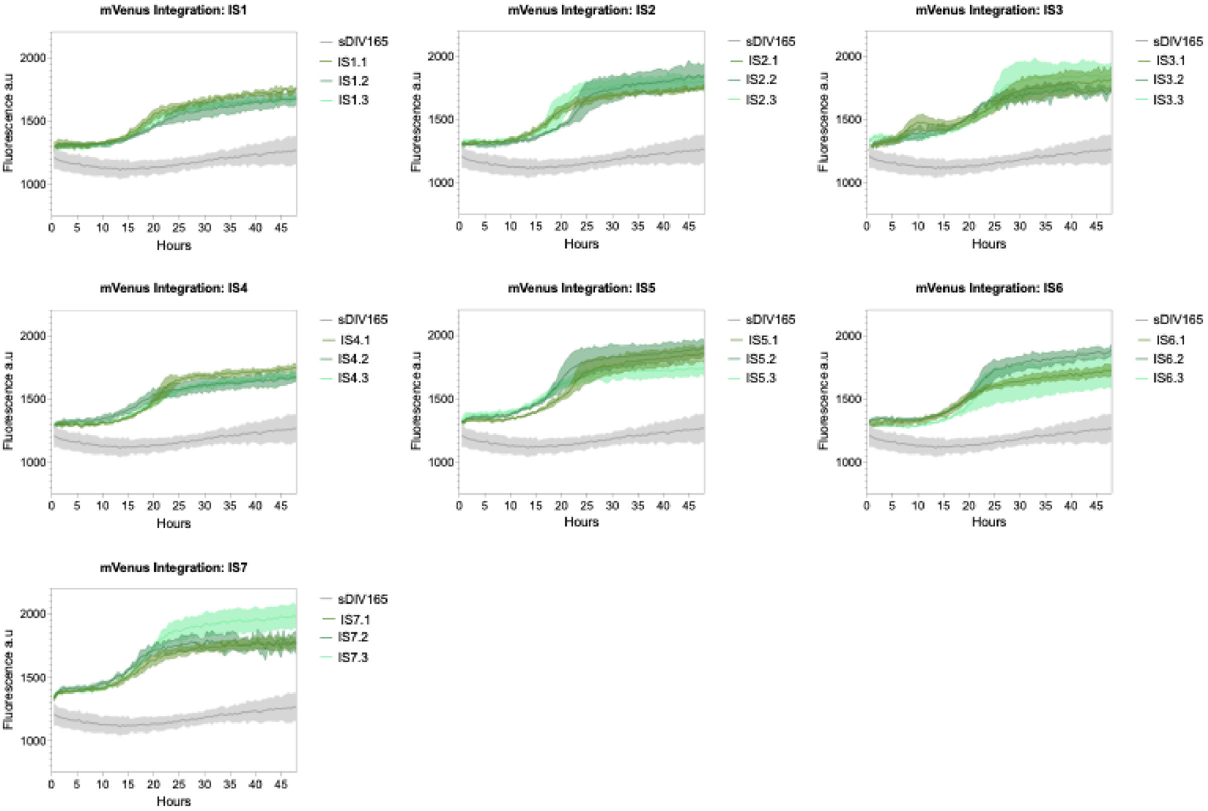


**Supplementary Figure S7. Fluorescence characterization**. All strains were cultured in YPD medium without selection at 28°C in 200 µL volumes, starting at OD600 0.2. Each validated transformant was cultured using three biological replicates (curves shaded in green) along with unmodified strain sDIV165 (grey shaded curves)

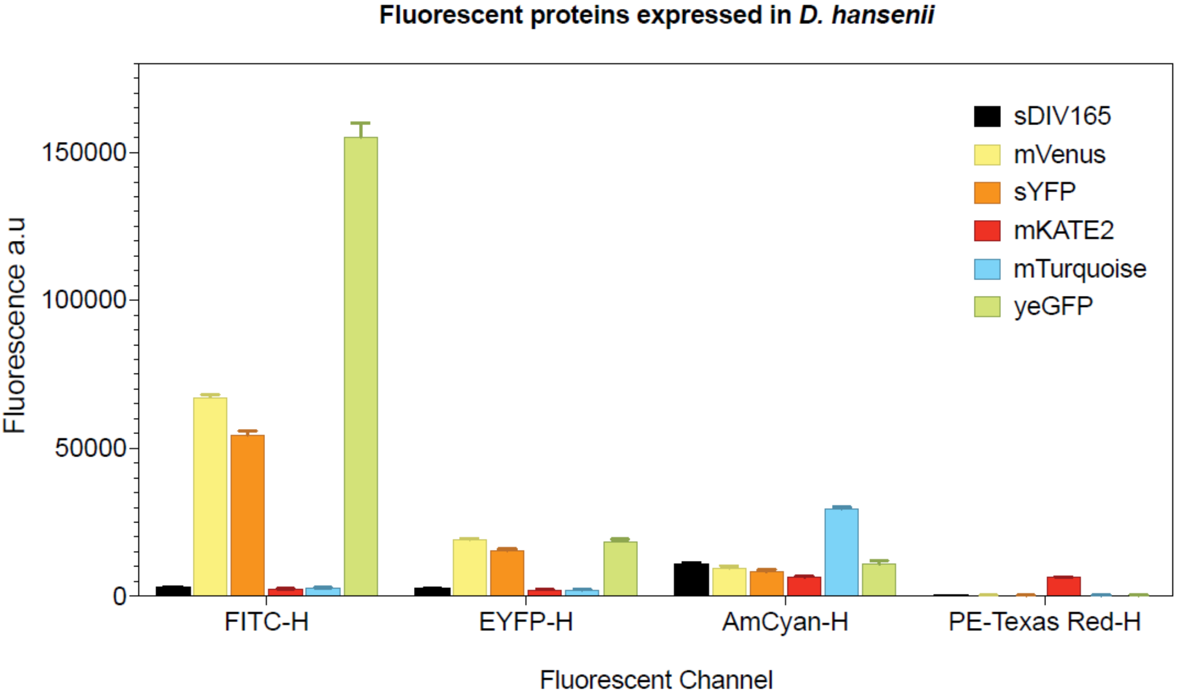


**Supplementary Figure S8. Flow cytometry analysis of fluorescence intensity (a.u.).** Each mutant strain was analyzed across four detection channels (FITC-H, EYFP-H, AmCyan-H, and PE-Texas Red-H). Black bars represent the non-fluorescent parent strain sDIV165; colored bars represent each fluorescent protein-expressing mutant (mVenus, yellow; sYFP, orange; mKate2, red; mTurquoise, blue; yeGFP, light green). Data shown as mean ± SD of three biological replicates.

### Supp Tables Online

Supplementary Table 1. Sequences Primers, plasmids (available as a separate file)
